# A murine model for Usutu virus reveals infection of reproductive organs and potential sexual transmission

**DOI:** 10.64898/2026.12.21.775729

**Authors:** Lucía Carrau, Ayelen Toro, Verónica Rezelj, Ferdinand Roesch, Álvaro Fajardo, Pilar Moreno, Gonzalo Moratorio, Marco Vignuzzi

## Abstract

Flaviviruses display remarkable evolutionary adaptability, enabling them to exploit diverse hosts and transmission routes beyond the classical arthropod vector. Here, we characterized a susceptible murine model for Usutu virus (USUV) infection and used it to investigate viral dissemination and tissue tropism. Using an immunodeficient mouse model, we show that USUV establishes productive infection in male reproductive tissues and can be sexually transmitted to naïve females, revealing a previously unrecognized route for this expanding flavivirus. These findings suggest that the sexual route may broaden transmission capacity among arboviruses, reflecting their evolutionary plasticity. Overall, our work provides a versatile preclinical framework for dissecting the biological determinants that shape arbovirus transmission and adaptation.

**Author Summary:** Mosquito-borne viruses can adapt to new hosts and transmission routes, helping them persist and spread in changing environments. Usutu virus (USUV) is an emerging mosquito-borne virus, but important aspects of its biology remain poorly understood. In this study, we used a murine model to investigate how USUV spreads throughout the body after infection. We found that the virus efficiently infects reproductive tissues. We also detected viral RNA in females after mating with infected males, suggesting that mating may represent a route of viral transfer under these experimental conditions. These findings reveal a previously unrecognized aspect of USUV biology and suggest that transmission routes beyond mosquito bites may contribute to the adaptability of these viruses. More broadly, our work provides a useful experimental framework for investigating alternative transmission routes and the biological factors that shape virus transmission and adaptation.

## Introduction

Emerging pathogens represent a recurrent threat against global health, with major sanitary and economic consequences, as evidenced during the COVID-19 pandemic. Climate change, globalization, and changing human behavior have been shown to be major drivers of pathogen emergence. Among these, arboviruses have a high potential of (re)emergence, particularly those transmitted by mosquitoes, since they have expanded their geographic localization to farther global reaches (1–5). In fact, in the last three decades arboviruses have been responsible for many large outbreaks, such as West Nile virus (WNV) across the US in 1999 (6,7), the introduction and spread of chikungunya virus throughout the Americas in 2013 (8), the Zika virus (ZIKV) epidemic in Brazil and other Latin-American countries in 2015 (9–11), and the recurring dengue virus epidemics in all tropical regions, including the unprecedented large-scale outbreaks reported in 2024 (12). Overall, it is estimated that 4 billion people are currently at risk of contracting a disease of arboviral origin, highlighting the substantial public health risk posed by these viruses (13–16). Importantly, although effective vaccines exist for yellow fever virus, Japanese encephalitis virus, chikungunya virus, and more recently dengue virus, there are still no licensed antiviral treatments for human arboviral infections (17–19). Although arthropod-borne transmission remains the primary route for most arboviruses, the ZIKV epidemic in the Americas fundamentally changed our understanding of arbovirus biology and transmission. Extensive epidemiological and experimental investigations revealed that ZIKV could be transmitted not only by mosquitoes but also through sexual and vertical routes and established its association with congenital abnormalities and neurological disease (20–22). Viral RNA has also been detected in multiple body fluids, including saliva (23), urine (24,25), semen (24,26), and breast milk (27), highlighting the ability of ZIKV to disseminate beyond the classical vector-host cycle. Experimental mouse models subsequently became instrumental in defining viral kinetics, tissue tropism, and the efficiency of male-to-female transmission. Importantly, evidence of sexual transmission has also emerged for dengue virus (28), suggesting that this capacity may not be unique to or even restricted to ZIKV (22,29). Together, these observations raise a broader question: which emerging arboviruses possess similar biological capacities that remain unrecognized because they have not yet produced outbreaks large enough to reveal them? Addressing this question requires experimental animal models capable of recapitulating systemic dissemination, tissue tropism, and host-virus interactions beyond cell culture systems, enabling the investigation of alternative transmission routes before widespread emergence. Whether reproductive-axis involvement represents an isolated characteristic of a few arboviruses or a broader biological feature among arboviruses remains largely unexplored. To address this gap, we developed a mouse model for Usutu virus (USUV), an emerging orthoflavivirus of growing public health concern (30). First isolated in 1959 from a *Culex neavei* mosquito collected near the Usutu River in present-day Eswatini (31), USUV has since circulated extensively throughout Africa (32). Following its first detection in Europe in 2001 (33), USUV was associated with major avian epizootics and became established across much of the continent, where it co-circulates with WNV in shared mosquito and avian hosts (30,34,35). Moreover, serological cross-reactivity with WNV may have contributed to underestimating USUV circulation (36). In humans, USUV is primarily associated with asymptomatic or mild infections but can cause severe neurological disease in some cases (37,38). Despite its growing geographic footprint, little is known about its capacity to exploit non-vector routes of transmission. Recent experimental work has shown that USUV can infect human placental explants and induce congenital defects in mice, suggesting a potential for vertical transmission and fetal damage (39). Although previous studies have used murine models to investigate USUV pathogenesis, viral dissemination to reproductive tissues and the possibility of sexual transmission have not been explored (40–43). Here, we reveal the potential of USUV for sexual transmission and provide a framework for investigating non-vector transmission routes of arboviruses.

## Methods

### Cells

Vero and Vero E6 (ATCC) cells were maintained in Dulbecco’s Modified Eagle’s Medium (DMEM, Thermo Fisher) supplemented with 10% fetal bovine serum (FBS, Thermo Fisher) and 1% penicillin-streptomycin (P/S, Thermo Fisher) at 37°C in 5% CO_2_.

### Virus

The USUV TMN-2016 strain was obtained from the European Virus Archive (reference: 011V-02153). The working stocks were generated from a passage 2 virus, titrated by plaque assay, verified by sequencing, and stored at -80°C until further use. For stock titration, Vero E6 cells were seeded into 24-well plates at 2.5×10^5^ cells per well on the day prior to titration. Virus stocks were serially diluted (10-fold) in DMEM, and 100 μL of each dilution was transferred to confluent cells for 1 h at 37°C. After incubation, an overlay of DMEM, 2% FBS, 1% penicillin/streptomycin, and 0.8% (wt/vol) agarose (Invitrogen) was added. Five days after infection, cells were fixed with 4% formalin, stained with 0.2% crystal violet, and plaque forming units were counted to determine viral titers.

### Animals

All mice employed in this study were housed in Institut Pasteur’s animal facility under biosafety level 3 isolators and handled in compliance with the Animal Committee regulations and guidelines of Institut Pasteur Paris France. Experiments were performed under protocol number 190113, approved by the Ethics Committee on Animal Experimentation (CETEA) and under protocol number DOINBC-6347.02 approved by the USAMRMC Animal Care and Use Review Office (ACURO). Wild type (WT) 129 mice were purchased from Charles River laboratories, while AG129 colonies which lack functional type I and type II IFN receptors were bred in Institut Pasteur’s animal facility. Animals were housed under conditions compliant with European Convention ETS 123 guidelines, including controlled temperature (20± 1 °C), humidity (30–70%), and photoperiod (12/12-hour light/dark cycle), and maintained according to FELASA recommendations for health monitoring.

### Establishment of the infection model

Initial infections were performed in WT 129 male mice (4- to 6-week-old) using three experimental groups: PBS inoculated mice (n = 5), USUV-infected mice (n = 5), and USUV-infected mice previously treated with an antibody that blocks the type I IFN receptor to increase susceptibility to viral infection (n = 5). For this, on the day prior to infection 1 mg of type I IFN-α/*β* receptor antibody (BD Biosciences) was administered via intraperitoneal injection. For experiments involving AG129 male and female mice (4- to 6-week-old), three experimental groups were included: infected males (n = 5), infected females (n = 5), and mock-infected female mice that received PBS alone (n = 5).

To perform footpad subcutaneous infections, mice were anesthetized with a mix of Ketamine (110 mg/kg)/Xylazine (10 mg/kg) administered via intraperitoneal injection. Then, infection was performed by subcutaneous injection in the left footpad with PBS or 10^4^ PFU of virus. For both experiments, mice were weighed weekly and monitored daily for the presence of symptoms. At 4 days post-infection (dpi) footpad swelling was measured as the height at the midpoint of the hind foot using a digital caliper. At 2, 4 and 6 dpi, AG129 mice were bled from the submandibular vein in Microtainer blood collection tubes (BD). Serum was separated by centrifugation and stored at −80°C for viremia quantification. Following sera collection, AG129 mice were humanely euthanized by deep anesthesia and cervical dislocation, and footpad, brain, pancreas, stomach, intestine, kidney, liver, spleen and testes or ovaries and vagina were collected for RNA extraction followed by viral load quantification by RT-qPCR.

### Evaluation of sexual transmission

For sexual transmission experiments, male mice were infected as previously described. After 3 days, male mice (n=4) were housed individually with a naive female (n=4) before the start of dark cycle to enable mating. This time point was selected to allow systemic infection to progress before the expected onset of overt clinical disease, thereby reducing the likelihood that infection-associated morbidity would interfere with mating behavior. The presence of a vaginal plug was monitored daily as an indicator of successful mating. The following morning, males were euthanized and organs were harvested and processed as described before. Females were either euthanized and target organs collected as described or placed back together to ensure appropriate social housing conditions. Weight change and symptom onset were monitored daily, and sera was collected at indicated time points.

### Tissue collection and processing

Target organs and tissues were collected into Precellys tubes containing ceramic beads for hard or soft tissue and 600 µl of DMEM with 2% FBS. Samples were stored at −80°C or immediately homogenized in a Precellys 24 homogenizer (Bertin technologies) at 5,000 rpm for 2 cycles of 20 seconds, followed by centrifugation for 5 min at 5,000 × g.

### RNA extraction and viral burden quantification by RT-qPCR

Cleared virus supernatants (100 µL) were employed for RNA extraction using Direct-zol-96 RNA (Zymo Research) and eluted in 40 µl of water. Viral burden was quantified by RT-qPCR (Luna Universal Probe One-Step RT-qpcr, New England Biolabs), expressed as PFU equivalents using a standard curve generated from virus stocks of known infectious titer, and normalized to GAPDH. Each reaction contained 2 µL of viral RNA, 1.8 μM forward primer (5′-GCTCTCAACACATTCACCAACATTG-3′) and reverse primer (5′-TTTCTTCTCCGTTCTCAAAGAGCC-3′), 0.27 M trehalose, 0.9 M betaine, 2 mg/mL bovine serum albumin (BSA), and 0.03 µM of probe (5′-[6-FAM]-ATTGGGCAGGAACATCTGGAAAGTCTTCCCCGG-3′, where FAM is carboxyfluorescein) in an Applied Biosystems QuantStudio 6 thermocycler. The reaction was performed at 55°C for 20 minutes, followed by a 5-minute incubation at 95°C, and then by 40 cycles at 95°C for 10 seconds and extension at 60°C for 1 minute. A standard curve was included in each run derived from RNA extracted from a known concentration of USUV virus stock.

### Statistical analyses

Data were analyzed with Prism 8 software (GraphPad) and are presented as means ± standard deviation (SD). *P* values of >0.05 were considered nonsignificant and the chosen method of statistical analysis is described in each figure legend. No samples or infected animals were excluded from analysis.

## Results

### AG129 mice support systemic USUV infection

In order to characterize a suitable mouse model for USUV infection, we first infected 129 WT male mice, either untreated or pre-treated with a single dose of an antibody that blocks the interferon-ɑ/β receptor 1 (IFNAR1 ab) (**Fig 1a**), as this approach has previously been shown to allow significant viral replication of chikungunya virus (44) and ZIKV(45) in this mouse model. Mice were infected via footpad subcutaneous injection with 10⁴ PFU of USUV (**Fig1a i**). No significant weight loss or clinical signs were observed for up to 7 dpi compared with the mock-infected group (**Fig 1a ii**). Mild footpad swelling was detected at 4 dpi in infected mice pre-treated with IFNAR1 ab, suggesting a localized inflammatory response (**Fig 1a iii**). Daily sera collected from 2 to 7 dpi showed no detectable viral RNA by RT-qPCR, indicating an absence of detectable viremia in either infected group.

**Fig 1.**
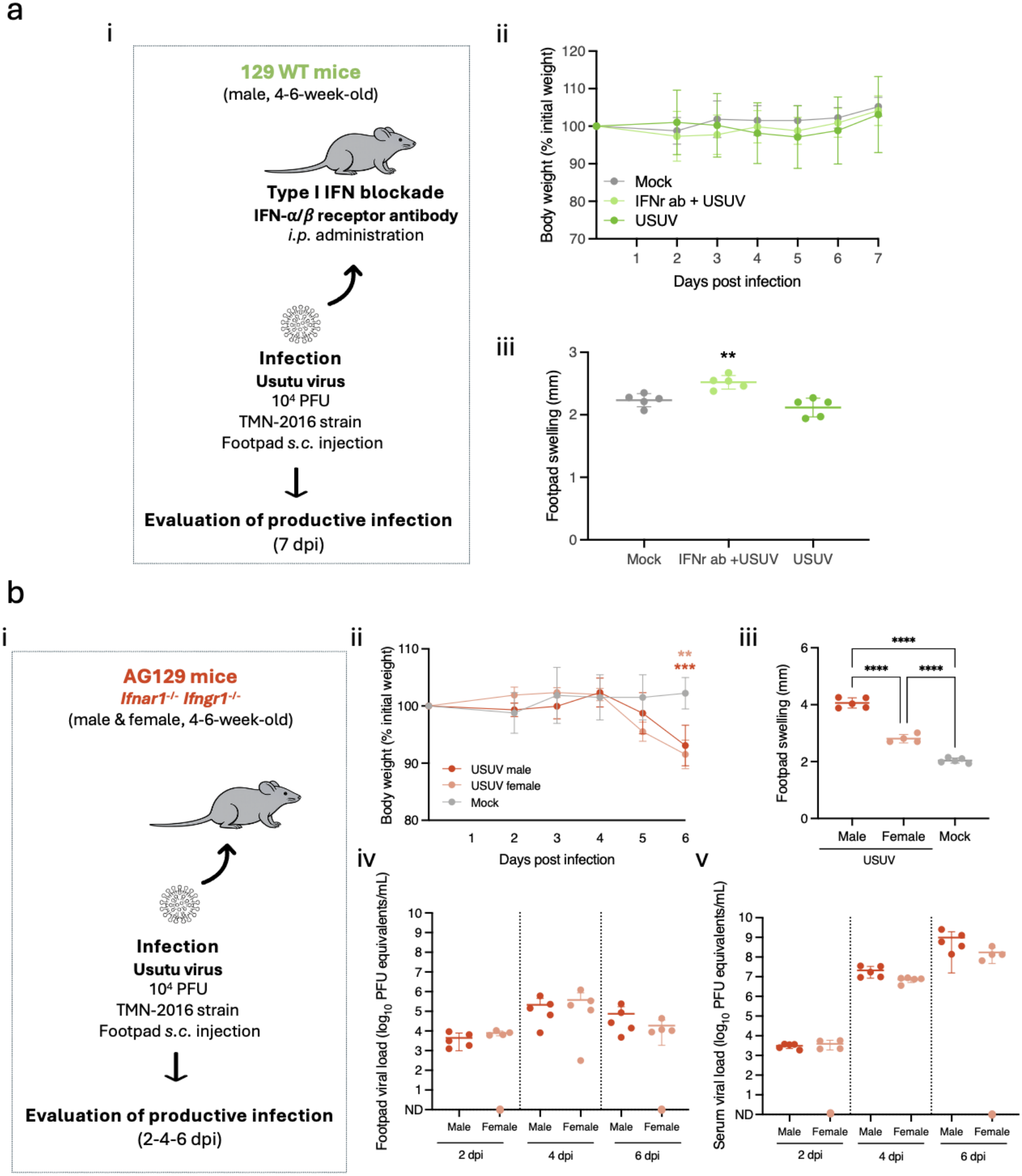
Development of Usutu virus pathogenesis model. **a) i.** 129 WT male mice were treated with type I IFN-*α*/*β* receptor antibody (IFNr ab, 1 mg, *i.p.*) on the day prior to infection. USUV infection was performed by subcutaneous injection in the left footpad with a viral inoculum of 10^4^ PFU. Mock-infected mice received the PBS diluent alone. Mice were weighted and monitored daily for presence of symptoms. Experimental groups: infected mice (USUV group, n = 5), infected mice previously treated with IFNr ab (IFNr ab + USUV group, n = 5), and mock-infected mice that received PBS alone (Mock group, n = 5). **ii.** Evaluation of body weight loss in mock (grey), IFNr ab + USUV (light green), USUV (intense green) groups. **iii.** Evaluation of footpad swelling at 4 dpi in mock (grey), IFNr ab + USUV (light green), USUV (intense green) groups. All graphs show the mean and SD. One-way ANOVA with Tukey’s multiple comparison was carried out. **p<0.01. **b) i.** AG129 mice (male and female, 4-6-week-old) were infected by subcutaneous injection in the left footpad with 10^4^ PFU of virus (TMN-2016 strain). On 2, 4 and 6 dpi, sera and footpad were collected for RNA extraction followed by viral load quantification by RT-qPCR. **ii.** Evaluation of body weight loss in mock (grey, n=5), female infected mice (USUV female, orange, n=5), and male infected mice (USUV male, red, n=5). **iii.** Evaluation of footpad swelling at 6 dpi in mock (grey, n=5), female infected mice (USUV female, orange, n=5), and male infected mice (USUV male, red, n=5). **iv.** Evaluation of footpad viral load (log_10_ PFU equivalents/mL) in male infected (red) and female infected (orange) mice at 2, 4 and 6 dpi. **v.** Evaluation of serum viral load (log_10_ PFU equivalents/mL) in male infected (red) and female infected (orange) mice at 2, 4 and 6 dpi. All graphs show the mean and SD. One-way ANOVA with Tukey’s multiple comparison was carried out. **p<0.01, ***p<0.001, and ****p<0.0001.

Since productive infection was not detected in 129 WT mice regardless of IFNAR1 blockade, we next evaluated AG129 mice (IFN-α/β/γR⁻/⁻) (**Fig 1b**), a highly susceptible model for flavivirus infection, including dengue, ZIKV, and WNV (46). Male and female mice were infected via subcutaneous injection with 10⁴ PFU of the USUV. Body weight was recorded daily, and serum and tissue samples were collected at 2, 4 and 6 dpi (**Fig 1b i**). Infected male and female mice began to lose weight from day 5 onwards compared with the mock-infected group (**Fig 1b ii**). Footpad swelling at 2 dpi was significantly greater in infected males and females than in mock-infected animals, with males exhibiting greater swelling than females (**Fig 1b iii**). Viral RNA levels peaked at the inoculation site at 4 dpi in both sexes, with no significant differences between males and females at any time point (**Fig 1b iv**). Finally, serum viral loads peaked at 6 dpi, again with no significant differences between male and female mice (**Fig 1b v**).

Taken together, these results indicate that immune-deficient mice display productive USUV replication, whereas WT mice are not susceptible to infection, even with IFNAR1 is blocked. Therefore, we proceeded with immune-deficient models to study the *in vivo* replication dynamics of USUV.

### USUV exhibits systemic spread across multiple organs

To characterize the *in vivo* replication dynamics of USUV in immune-deficient mice, we first assessed the extent of systemic dissemination across major organs (**Fig 2**). AG129 mice were inoculated subcutaneously in the footpad with 10⁴ PFU of USUV and analyzed at 2, 4, and 6 dpi (**Fig 2a**). Viral RNA levels were quantified in the spleen, liver, kidneys, stomach, intestine, pancreas, and brain. Overall, both male and female mice showed widespread dissemination across all organs, with viral loads increasing over time. The highest viral loads were detected in the spleen, liver, and kidneys (**Fig 2b i-iii**). Notably, the spleen was the only organ in which viral loads were consistently detected as early as 2 dpi in all mice (**Fig 2b i**). In the remaining organs, viral RNA became detectable only by 4 dpi in both groups (**Fig 2b iii-vii**), except in the liver, where detectable levels at 4 dpi were observed only in male mice (**Fig 2b ii**). It is worth noting the presence of viral RNA in the brain as early as 2 dpi in some animals (**Fig 2b vii**), consistent with the known neurotropism of USUV. No statistical differences were observed between male and female mice in any organ at any time point. Together, these data reveal a consistent pattern of systemic viral RNA dissemination across multiple organs, with similar kinetics in both sexes.

**Fig 2.**
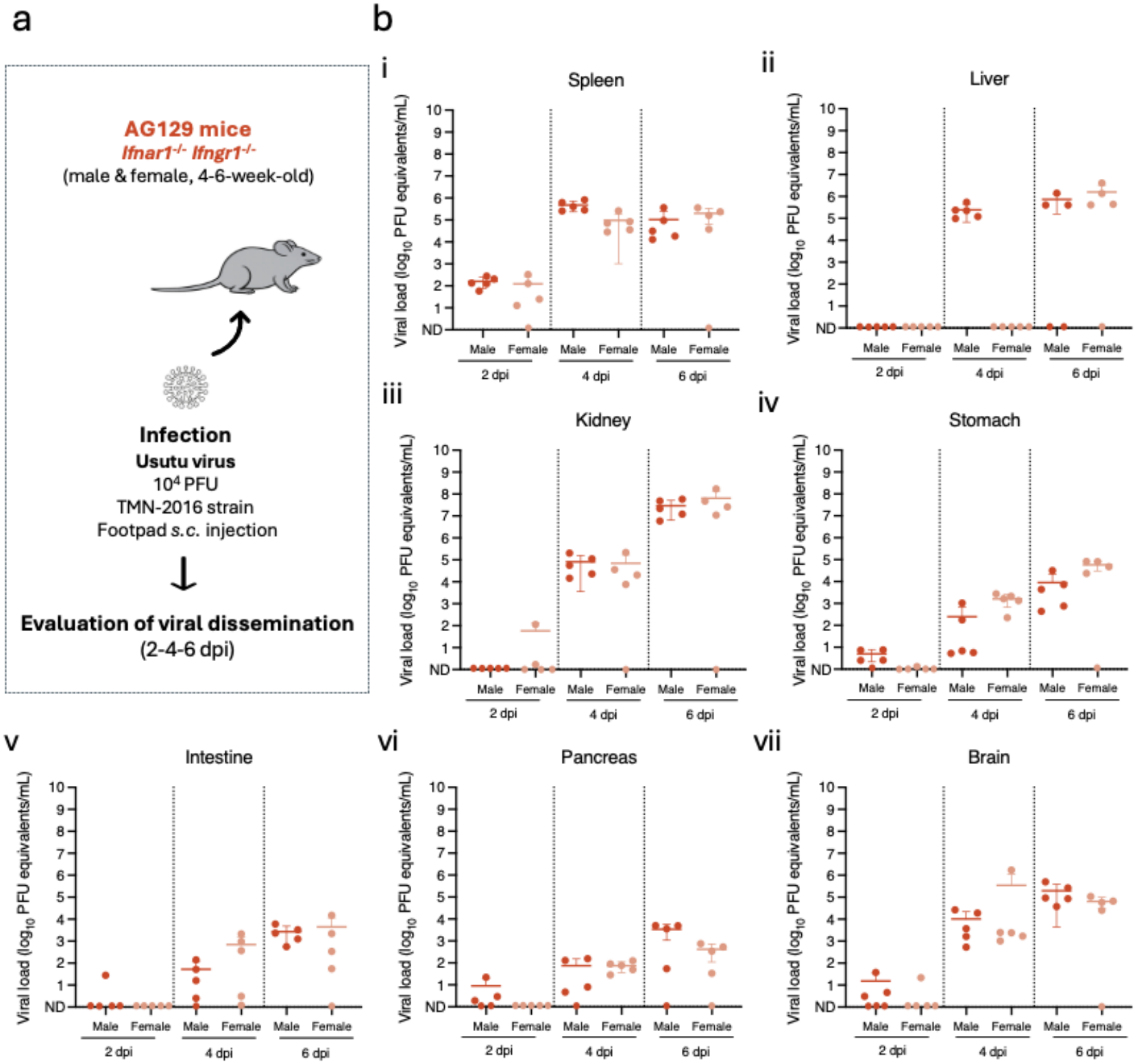
*In vivo* replication dynamics of Usutu virus. **a)** AG129 mice (male and female, 4-6-week-old) were infected by subcutaneous injection in the left footpad with 10^4^ PFU of virus (TMN-2016 strain). On 2, 4 and 6 dpi, spleen, liver, kidney, stomach, intestine, pancreas, and brain were collected for RNA extraction followed by viral load quantification by RT-qPCR. **b)** Evaluation of viral load (log_10_ PFU equivalents/mL) in male infected (red) and female infected (orange) mice at 2, 4 and 6 dpi in spleen (**i**), liver (**ii**), kidney (**iii**), stomach (**iv**), intestine (**v**), pancreas (**vi**), and brain (**vii**).

### USUV dissemination to reproductive tissues supports sexual transmission

Given the systemic dissemination of USUV observed in both sexes, we next examined viral presence in reproductive organs (**Fig 3a i**). In males, high viral RNA levels were detected in the testes at 4 dpi and increased further by 6 dpi (**Fig 3a ii**). In females, viral RNA was detected in the ovaries as early as 2 dpi, and in the vagina of all animals by 4 dpi, with one female already positive at 2 dpi (**Fig 3a iii**).

**Fig 3.**
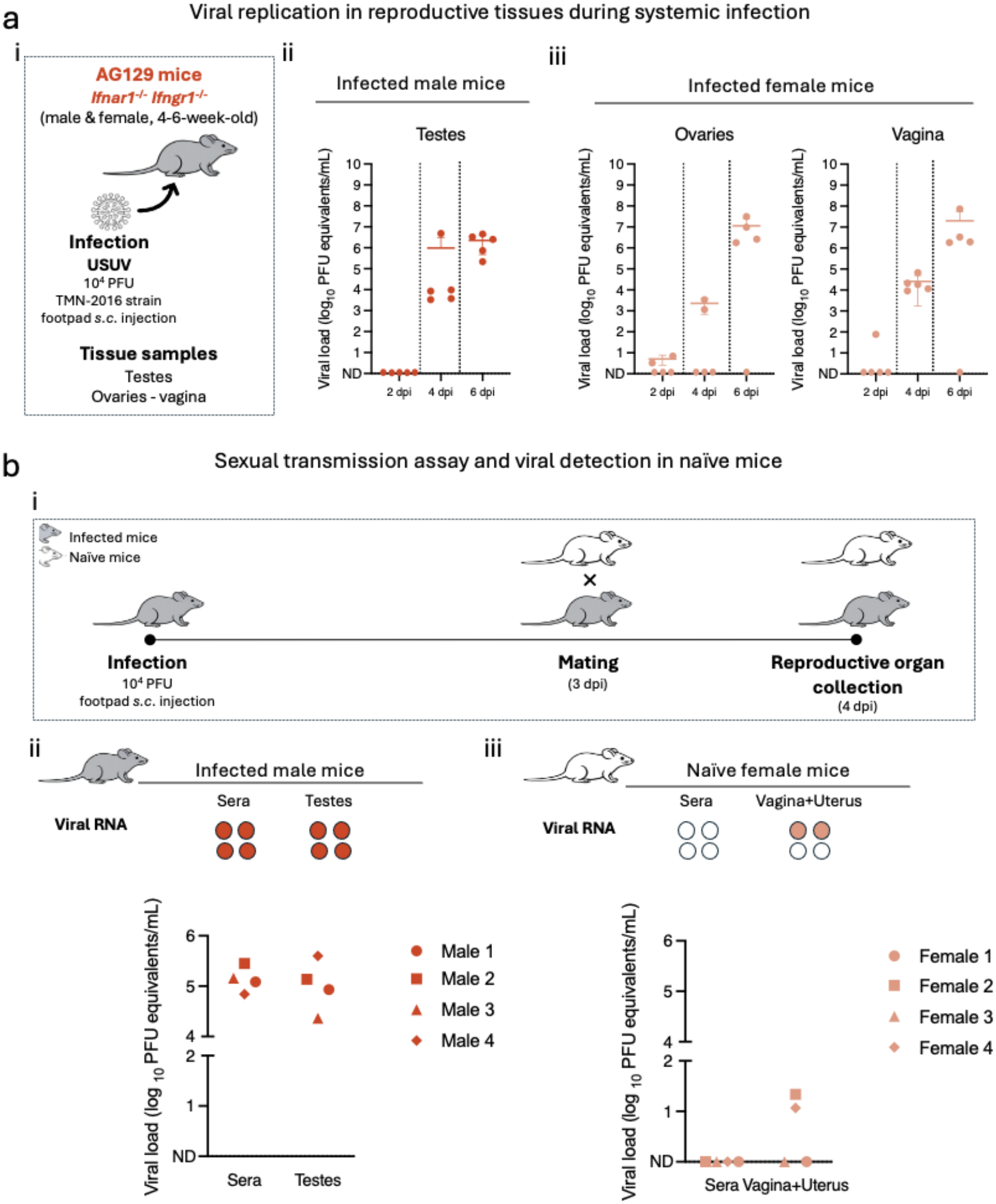
Assessment of the sexual transmission potential of Usutu virus. **a) i.** AG129 mice (male and female, 4-6-week-old) were infected by subcutaneous injection in the left footpad with 10^4^ PFU of virus (TMN-2016 strain). On 2, 4 and 6 dpi, reproductive tissues were collected for RNA extraction followed by viral load quantification by RT-qPCR. **ii.** Evaluation of viral load (log_10_ PFU equivalents/mL) of infected male mice in testes at 2, 4, and 6 dpi. **iii.** Evaluation of viral load (log_10_ PFU equivalents/mL) of infected female mice in ovaries and vagina at 2, 4, and 6 dpi. **b) i.** AG129 male mice were infected by subcutaneous injection in the left footpad with 10^4^ PFU of virus (TMN-2016 strain). After 3 days, male mice (n=4) were housed individually with a naive female (n=4). The following morning, males were euthanized, organs collected and RNA extraction was performed for viral load quantification by RT-qPCR. **ii.** Evaluation of the presence of viral genome in sera and testes of infected male mice. Each circle represents an individual animal, with filled circles indicating those positive for viral genome detection. The lower panel shows the quantification of viral load (log_10_ PFU equivalents/mL). **iii.** Evaluation of the presence of viral genome in sera and vagina+uterus of naïve female mice. Each circle represents an individual animal, with filled circles indicating those positive for viral genome detection. The lower panel shows the quantification of viral load (log_10_ PFU equivalents/mL).

Given the detection of high viral RNA levels in reproductive organs of male and female mice, we next assessed the potential of USUV for being sexually transmitted. AG129 males were infected via footpad subcutaneously with 10⁴ PFU of USUV and, at 3 dpi, were paired overnight with naïve females. The following morning (day 4), both males and females were euthanized, reproductive organs were collected, and viral presence was quantified (**Fig 3b i**). High viral RNA levels were detected in serum and testes of infected males (**Fig 3b ii**), a necessary condition for potential sexual transmission. Notably, viral RNA was recovered from the reproductive organs of 2 out of 4 females the morning after mating (**Fig 3b iii**), supporting male-to-female sexual transmission of USUV, as this represents the only plausible source of viral RNA in these tissues. However, under these experimental conditions, viral RNA detection was limited to this early time point and was not accompanied by evidence of established systemic infection or overt disease in recipient females.

As a close-contact control, we next evaluated whether USUV could be transmitted through alternative routes as a by-product of cohousing, such as fecal-oral or aerosol transmission. To this end, an AG129 female was infected on day 0 and, after 3 days, cohoused with naïve females. Exposed females were monitored daily for disease development, and urine and serum samples were collected for viral quantification at 12 days post exposure (**S1a Fig.**). Although viral RNA was detected in the urine of the infected female (**S1b i Fig.**), no viral RNA was found in serum from naïve females (**S1b ii Fig.**), and no weight loss (**S1c Fig.**) or clinical signs was observed, indicating no evidence for transmission via alternative routes. Together, these findings support that USUV has the potential to be sexually transmitted in AG129 mice, while showing no evidence of transmission through alternative close-contact routes.

## Discussion

In this work, we investigated the feasibility for non-vector transmission routes for USUV, an emerging arbovirus of increasing epidemiological relevance. Although USUV has expanded its geographic range and incidence in recent decades, its ability to exploit transmission pathways beyond the classical mosquito-borne cycle remains insufficiently characterized. Defining these alternative routes is essential for anticipating viral behavior, understanding host-virus interactions, and refining risk assessments for emerging arboviruses.

While characterizing these alternative transmission routes, we found that USUV reached reproductive tissues in both sexes following direct infection in immune-deficient mice. In males, viral RNA accumulated substantially in the testes by 4 and 6 dpi, and this reproductive-tract tropism was functionally relevant: infected males transmitted USUV RNA to naïve females, demonstrating that sexual transmission has potential to occur *in vivo*. In females, viral RNA was detected in the uterus and vagina, suggesting potential exposure of the fetus during maternal infection. These observations align with reports showing that USUV can infect human placental explants (39), reinforcing its ability to replicate in tissues relevant to sexual and maternal-fetal transmission.

Beyond establishing experimental and transmission models, our results provide insight into the biological behavior of USUV. Like for other flaviviruses, immunocompetent mice were refractory to infection by USUV, and IFNAR1 blockade resulted in only localized infection, suggesting that the type II IFN system may play a significant role in restricting viral spread. In contrast, in the highly immunocompromised AG129 model, USUV displayed broad organ tropism, infecting multiple peripheral tissues and, notably, the brain, raising the possibility of neurological relevance, as observed for other flaviviruses (47). Supporting our findings, extensive neuronal death and strong USUV antigen signals were observed in the brains of infected mice (40). Consistent with this, USUV has been shown to infect human brain tissue using a well-characterized human fetal organotypic brain slice culture model (48), and to infect human neural progenitor cells where it induces apoptosis (49), further supporting the relevance of our *in vivo* observations.

A limitation of this study is the use of immunocompromised AG129 mice, which limits assessment of the contribution of host immune responses to viral dissemination and transmission. Nevertheless, this model enabled characterization of systemic spread, reproductive tissue tropism, and sexual transmission following infection through a physiologically relevant route. A second limitation involve the inability to directly perform plaque assays to titer infectious virus in the tissues evaluated and thus had to rely on PFU equivalents from RNA conversion.

We initiated this work with the goal of refining a mouse model that allow USUV to be studied prior to the onset of severe outbreaks and in doing so found that the virus can exploit non-vector transmission routes. The experience with ZIKV illustrates the consequences of lacking such models: sexual transmission was recognized months into the epidemic, enabling cryptic spread despite vector-control measures and contributing to maternal infections and severe fetal outcomes (50). Anticipating viral behavior before large outbreaks occur is therefore essential for interrupting transmission chains more effectively.

In conclusion, we characterize a murine model of USUV infection that reveals systemic dissemination, reproductive tissue tropism, and male-to-female sexual transmission, providing a framework for the early evaluation of unconventional transmission routes in emerging arboviruses. Collectively, our findings suggest that arboviruses possess a remarkable biological adaptability that enables them to expand their tissue tropism beyond the classical vector-host cycle. These observations underscore the need to evaluate transmission pathways beyond mosquito-borne spread and highlight the importance of having adaptable experimental models available before arboviruses emerge or expand into new geographic regions.

## Supporting information

**S1 Fig.**
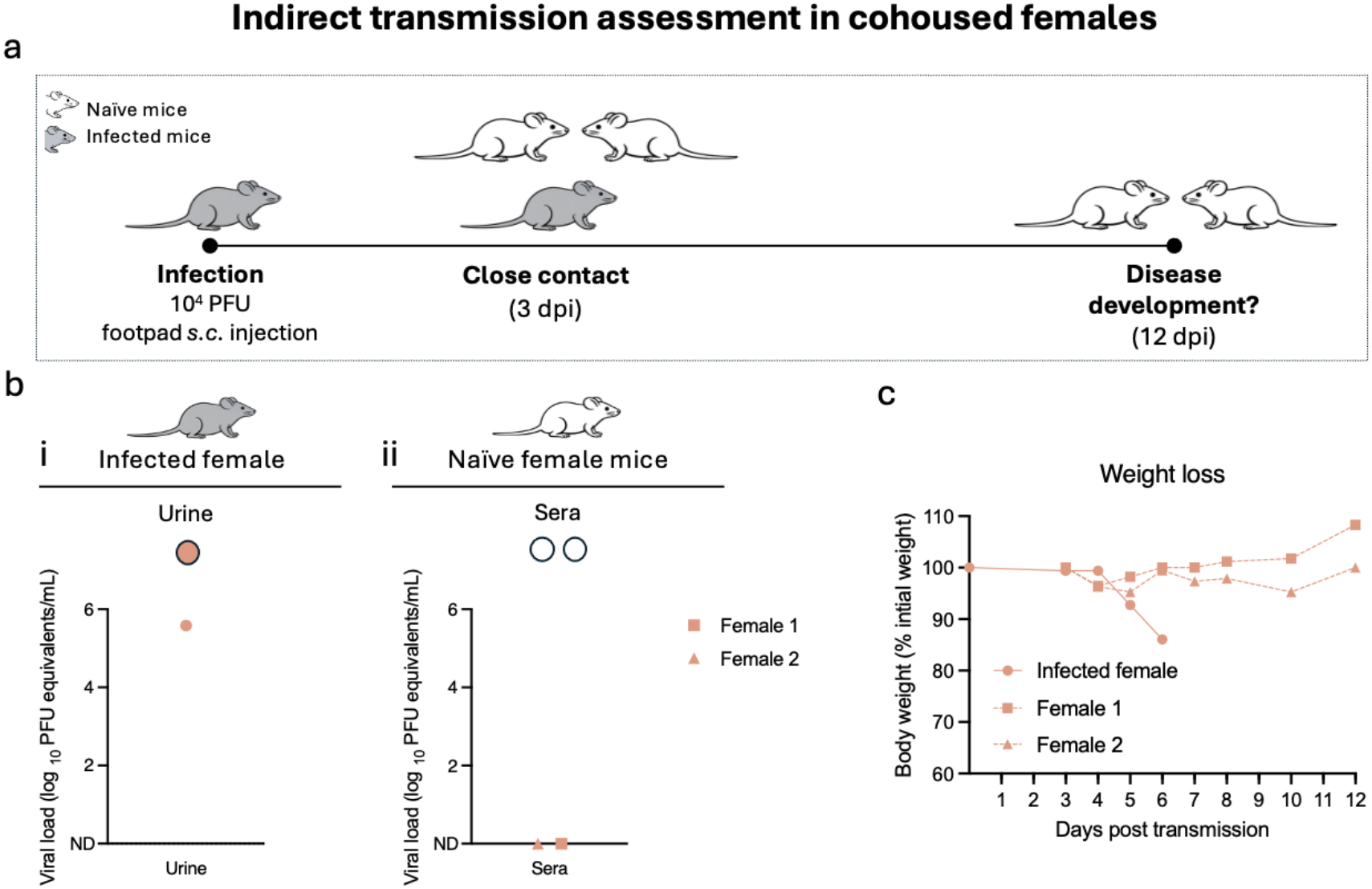
Indirect transmission assessment in cohoused females. **a)** As a close-contact negative control, we assessed potential USUV transmission through alternative routes during cohousing. AG129 female mice were infected on day 0 by subcutaneous injection in the left footpad with 10^4^ PFU of virus (TMN-2016 strain) and, after 3 days, housed with naïve females. Uninfected females were monitored daily for disease development, and urine and sera samples were collected for viral quantification. **b) i.** Evaluation of the presence of viral genome in urine of infected female mice. Each circle represents an individual animal, with filled circles indicating those positive for viral genome detection. The lower panel shows the quantification of viral load (log_10_ PFU equivalents/mL). **ii.** Evaluation of the presence of viral genome in sera of naïve female mice. Each circle represents an individual animal, with filled circles indicating those positive for viral genome detection. The lower panel shows the quantification of viral load (log_10_ PFU equivalents/mL). **c)** Evaluation of body weight loss in the infected female and naïve female mice.

